# EcDNA condensates self-organise into specialised oncogene regulatory machines

**DOI:** 10.64898/2026.12.23.776357

**Authors:** Mattia Conte, Sougata Guha, Sumanta Kundu, Mario Nicodemi

**Affiliations:** Dipartimento di Fisica, Università di Napoli Federico II, and INFN Napoli, Complesso Universitario di Monte Sant’Angelo, 80126 Naples, Italy

**Keywords:** extrachromosomal circular DNA, biomolecular condensates, phase separation, polymer physics, BRD4, 3D genome organisation, oncogene regulation, enhancer-promoter contacts

## Abstract

Extrachromosomal circular DNAs (ecDNAs) amplify oncogenes in aggressive cancers and cluster into nuclear condensates that boost oncogene transcription. How heterogeneous ecDNA species self-organise within the hubs is unknown, because microscopy cannot separate the many ecDNAs in a cluster, and conformation-capture methods merge contacts from different species, copies and molecules onto the reference genome. Here we develop a minimal, yet principled model from polymer physics of the heterogeneous population of ecDNAs in SNU16 gastric cancer cells, built from only CRISPR-CATCH sequence and BRD4 ChIP-seq data. Molecular dynamics simulations show that interactions mediated by BRD4-containing complexes are sufficient to drive phase separation of the rings into condensates, whose 3D structure is resolved at the single-molecule level and validated against HiChIP data (Pearson r = 0.9). Within the condensates, ecDNAs form contact domains *in cis* (TADs) and *in trans* (I-TADs) that are enriched in regulatory interactions involving known SNU16 oncogenes, such as *MYC* and *FGFR2*, and a previously overlooked lncRNA locus, *lncRNA-MC*. Each ecDNA species contributes a distinct combination of genes and enhancers to different I-TADs, and the species cooperate in this dynamic yet non-random architecture that enriches specific regulatory contacts beyond copy-number effects. EcDNA stoichiometry is self-tuned along the condensate radius: smaller, mobile enhancer-only and *FGFR2*-bearing rings interact predominantly in the core, whereas larger *MYC*- and *lncRNA-MC*-bearing rings populate the outer shells. Together, this reveals how the highly organised 3D structure of ecDNA condensates, self-assembled by phase separation, turns their heterogeneous DNA composition into specialised oncogene regulatory machines.

## INTRODUCTION

Extrachromosomal circular DNAs (ecDNAs) are frequently amplified to high copy number in cancer cell nuclei, where they promote oncogene expression and tumour evolution, and are associated with poor clinical outcomes^1–6^. Multiple ecDNA species with distinct genetic composition can coexist, generating substantial molecular diversity within and between cells^1–4,7–9^. Assembled from fragments of distant loci or different chromosomes, ecDNAs juxtapose oncogenes and enhancers in new combinations, creating regulatory landscapes absent from the reference genome, for instance rewiring enhancer interactions^1–4,10–13^. Additionally, ecDNAs can act as mobile enhancers, also engaging chromosomal loci to amplify transcription^1–4,6,14,15^.

EcDNA regulatory activity also extends beyond individual molecules. In many cancer types, dozens of these molecules assemble into transcriptionally active nuclear condensates, where gene promoters can access regulatory elements carried by their own and by neighbouring ecDNAs, boosting oncogene transcription beyond mere copy-number effects^1–4,7,15–17^. This regulatory role is consistent with the known function of other biomolecular condensates that organise biochemistry in space by sorting a subset of the cell’s molecules into specialised compartments, in both normal tissues and cancers^18–20^. Cooperation among ecDNA species can also persist across cell generations: in SNU16 gastric cancer, e.g., *MYC*- and *FGFR2*-bearing ecDNAs exhibit correlated copy numbers across cells and co-segregate during mitosis rather than assorting independently^21^. This suggests that ecDNA condensates have a compositionally structured, though dynamic and stochastic, organisation that facilitates gene regulation via cooperation of functionally complementary molecules^1^.

However, the physical and molecular mechanisms by which ecDNA condensates form, organise their components and function as regulatory units remain poorly understood. It remains unclear, for example, how heterogeneous ecDNA populations cluster and which molecular factors are required to orchestrate their architecture. Equally unresolved is how functionally specialised ecDNA types cooperate consistently within stochastic and variable condensates to generate selective, rather than indiscriminate, regulatory interactions. A further open question is why clusters raise transcription beyond copy-number effects when the overall enhancer-to-promoter ratio of the system is fixed. Finally, the spatial arrangement of different ecDNA species within a condensate and their respective regulatory roles remain to be established.

These questions are particularly relevant in SNU16 gastric cancer cells, where CRISPR-CATCH profiling resolved a highly heterogeneous population of ecDNAs^7^. This population includes megabase-long ecDNAs bearing *MYC* or *FGFR2*, assembled from fragments of chromosomes 8 and 11 (*MYC*) or chromosome 10 (*FGFR2*), and carrying H3K27ac-marked regulatory regions and enhancers. The cells also harbour much smaller rings, including enhancer-only ecDNAs that lack oncogenes and derive mainly from intergenic regions of chromosome 10. HiChIP assays provided indication of regulatory interactions among these molecules, leading to the concept of ecDNA specialisation, in which distinct ecDNA species contribute complementary functions to a shared regulatory environment^7,21^. However, these assays map all contacts onto the reference genome, whether they arise from different ecDNA species, from different amplified copies of the same genomic region, or from within a molecule (*in cis*) or between molecules (*in trans*). These maps therefore cannot, on their own, resolve the connectivity and three-dimensional structure of individual condensates and ecDNAs, to understand their regulatory activity; and microscopy cannot separate the many ecDNAs in a cluster. To reconstruct ecDNA structure, computational methods, such as ec3D^22^, have been proposed, but they return only an average conformation of single ecDNA molecules, not of multi-molecule condensates.

To address these questions, we developed a minimal polymer-physics model of the ecDNA population in SNU16 cells. The physics of ring polymers has been broadly studied for their applications to folding of biomolecules and circular DNAs^23–31^. Here, we use the Strings and Binders model, a polymer model of chromatin that has been extensively validated against Hi-C, GAM, SPRITE and multiplexed single-cell microscopy data^17,32–35^. We reconstructed the ecDNA species from CRISPR-CATCH data and represented each molecule as a distinct circular polymer. The inferred population reproduced WGS and CRISPR-CATCH profiles^7^ with a Pearson correlation of r = 0.8. We then asked whether the experimentally identified BRD4-mediated interactions^7,16^ are sufficient to account for the spatial organisation of the system. To test this, we mapped BRD4 binding sites from ChIP-seq data^7,16^ onto the polymers and modelled their interactions with diffusing multivalent BRD4-containing complexes. Finally, from Molecular Dynamics (MD) simulations we derived ensembles of three-dimensional conformations of the system. The genomic locations of genes and regulatory elements were also mapped to resolve at single-molecule resolution who is contacting whom and how.

We find that increasing BRD4 concentration above a threshold drives phase separation of the rings into condensates. When remapped onto reference-genome coordinates, the model-predicted contact matrix has a high correlation with independent H3K27ac HiChIP data (Pearson r = 0.9), hence validating the model derived structures, its minimal molecular ingredients and envisaged folding mechanism. Within condensates, rings establish contact domains both *in-cis* (TADs) and *in-trans* (I-TADs). These domains create local environments enriched, beyond copy-number expectations, in contacts between SNU16 oncogenes, such as *MYC* and *FGFR2*, regulatory sequences, e.g., enhancers *E1-E6* ^7,16^, and a previously overlooked lncRNA locus (*lncRNA-MC*). Genes outside of I-TADs, such as *POU5F1B*, show no such increase, illustrating how selective regulatory interactions patterns are established. Reference-remapped virtual 4C profiles from those viewpoints are also validated against the corresponding profiles derived from HiChIP data, providing further detailed support for the predicted contact patterns.

EcDNA species cooperate within condensates, and each contributes distinct combinations of genes and enhancers to different I-TADs, giving equivalent genomic loci different interaction preferences according to their molecular context. For example, *E4* on enhancer-only ecDNAs contacts *FGFR2* more than *MYC*, whereas *E4* on *MYC*-bearing ecDNAs preferentially contacts *MYC*. Inter-molecular contacts are stochastic but not random: while individual molecular configurations fluctuate, the statistical organization of the condensate, and consequently its specialised regulatory interactions, remains reproducible. EcDNA species are distributed radially in the condensate following a scaling behaviour between genomic size and radial distance: smaller, mobile enhancer-only and *FGFR2*-bearing species lie mainly in the core of the condensate, whereas larger *MYC*- and *lncRNA-MC*-bearing rings populate mainly the outer regions. As a result, the local stoichiometry of species varies systematically with radial position.

Together, our results resolve the non-random spatial organisation of ecDNA condensates at the single-molecule level and reveal how their heterogeneous species cooperate to assemble a new class of specialised oncogenic regulatory machines.

## RESULTS

### Polymer model of ecDNA condensates in SNU16 gastric cancer cells

We developed a polymer-physics model of ecDNAs in SNU16 nuclei, using CRISPR-CATCH data^7^ to infer the different ecDNA species to consider and their relative abundances (**Fig. 1a-c**). Hierarchical clustering of the CRISPR-CATCH profiles using Ward’s method identified six distinct, statistically representative ecDNA types, hereafter referred to as G1-G6 (**Fig. 1a,b**, **Supplementary Fig. 1a; Methods**), consistent with a further analysis based on the Akaike information criterion (**Supplementary Fig. 1b; Methods**).

**Figure 1.**
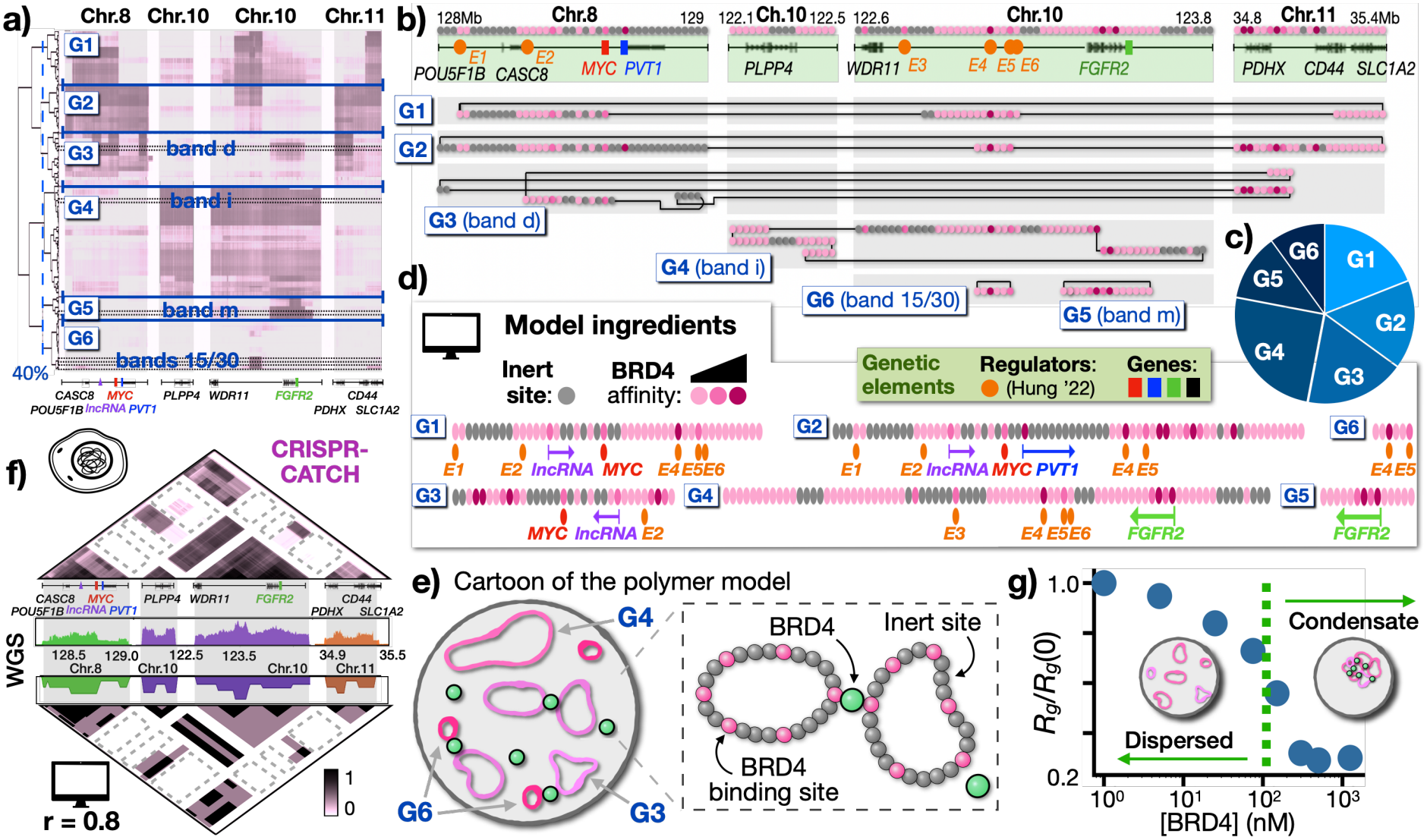
A polymer model of ecDNAs in SNU16 gastric cancer cells captures their molecular composition and BRD4-driven phase separation into condensates. **a)** CRISPR-CATCH data^7^ provide information on the genomic composition of SNU16 ecDNAs. The entire population can be clustered into six statistically representative groups, G1-G6. **b)** The six groups are made of the shown fragments from chromosome 8, 10 and 11. We use polymer physics to model the rings of the six classes and, **c)**, their relative abundance derived from CRISPR-CATCH data. **d)** Linearised representations of the circular polymers, with each bead corresponding to a 20 kb genomic window. BRD4-binding sites are assigned from SNU16 BRD4 ChIP-seq profiles^7^, with shades of magenta indicating increasing effective binding affinity and grey beads representing inert sites (**Methods**). Genes and regulatory elements *E1-E6* (orange) are mapped along each polymer according to their experimentally reported genomic positions^7^. **e)** In the model, the rings are included in a fixed volume where they interact with a given concentration of diffusing multivalent BRD4 binders (green circles), which can bridge cognate sites within and between rings. The Brownian dynamics of polymers and binders is investigated by Molecular Dynamics simulations (**Methods**). **f)** *In silico* WGS and CRISPR-CATCH correlation profiles have both a Pearson correlation *r* = 0.8 with the corresponding experimental data^7^, showing that the model population matches the genomic composition and abundance of SNU16 ecDNAs (dashed rectangles highlight areas devoid of inter-fragment reads). **g)** In the model, increasing BRD4 concentration drives a phase transition from a state in which the rings are spatially separated and randomly folded (dispersed state) to a phase where they form a condensate (condensed state). The transition is identified by the sharp drop of the normalized mean gyration radius of the system, *R*_g_/*R*_g_(0), as a function of [BRD4].

The six groups match the major ecDNA types previously discovered in SNU16 cells^7,21^ and include distinct combinations of oncogenes, regulatory elements and rearranged genomic fragments (**Fig. 1b**). The shortest model ring, G6, corresponds to CRISPR-CATCH “bands 15/30”^7^, an enhancer-only ecDNA, approximately 120 kb long, marked by high levels of H3K27ac, deriving from the intergenic region between *WDR11* and *FGFR2* on chromosome 10; G5 corresponds to “band m”^7^, a 280 kb, *FGFR2*-bearing ecDNA deriving from chromosome 10; the largest, G4, is “band i”^7^, a 1.6 Mb ring formed by a more complex arrangement of DNA segments from chromosome 10, including *FGFR2*; G3 corresponds to “band d”^7^, a 620 kb long *MYC*-bearing ecDNA made of multiple fragments mostly from chromosomes 8 and 11, as much as G2 and G1, megabase-sized ecDNAs carrying respectively *MYC* and *PVT1*, and *MYC*, along with distinct combinations of genes and regulatory elements from chromosomes 8, 10 and 11.

To investigate how these different ecDNAs fold and interact at the single-molecule level, we represented each group as a coarse-grained circular polymer using a well-established polymer model of chromatin, the Strings and Binders (SBS) model^17,32–35^. Each ring in the model is a self-avoiding (SAW) chain of beads, with each bead representing a 20 kb genomic window (**Fig. 1d**).

We then asked whether experimentally identified BRD4-mediated interactions^16^ are sufficient to account for the spatial organisation of this heterogeneous ecDNA population. To test this, the model considers *n* polymer rings, included in a given volume (a proxy for the nuclear volume) unentangled, together with diffusing multivalent BRD4-containing complexes that can bind and bridge cognate sites along the polymers, thereby mediating contacts between ecDNA molecules (**Fig. 1e; Methods**). The BRD4 binding sites on the chains (magenta in **Fig. 1b,d,e**) were mapped from SNU16 BRD4 ChIP-seq profiles^7^. Their binding affinities are determined based on the intensity of their respective ChIP-seq signals (**Methods**) and are set within the weak biochemical energy range of 2.25 *k*_B_*T* to 6.25 *k*_B_*T* (different shades of magenta in **Fig. 1d**), consistent with experimental measures on BRD4 affinity and prior chromatin models^17,36,37^. For simplicity, in the model we refer to the model binders as BRD4 molecules, yet they can more generally represent coarse-grained complexes of BRD4 and associated cofactors, such as MED1. Genes and regulatory elements annotated by Hung et al.^7^ were also mapped at their corresponding location along each ring polymer to track their position in 3D (**Fig. 1d**).

The system of rings and binders undergoes Brownian dynamics, investigated by Molecular Dynamics (MD) computer simulations^17^ (**Methods**). Each MD run, representing a single nucleus, involves *n* = 20 rings drawn from the six ecDNA species G1-G6, in proportion to their relative abundances from CRISPR-CATCH data^7^ (**Fig. 1c**; **Methods**). We chose *n* = 20 as a compromise between computational cost and the experimentally reported estimate of dozens of ecDNA molecules per condensate^7,16^. We also considered model variants with different affinity windows or number of rings and found analogous results (**Supplementary Fig. 2**; see below). Additionally, to test the effect of cell-to-cell variability in ecDNA content, we also ran simulations in which the composition of each run was sampled at random according to the same relative abundances, with a mean of *n* = 20, and obtained similar results (**Methods**).

Finally, to benchmark the model, we compared the genetic sequences and relative abundances of the inferred polymer population against experimental data from SNU16 ecDNAs^7^. *In silico* calculations of the WGS profile and of the correlation matrix of CRISPR-CATCH data for the six inferred species, weighted by their estimated abundances, showed strong quantitative agreement with experimental measurements (Pearson r = 0.8 in both cases), confirming that our simplified model faithfully captures the underlying molecular composition of the system (**Fig. 1f**; **Methods**).

Depending on BRD4 concentration, we find that the polymer system spontaneously enters one of two major thermodynamic phases corresponding to two distinct classes of 3D conformations^17,38,39^. At low BRD4 concentrations, the ecDNA rings remain in a dispersed phase, in which individual chains are randomly folded and uniformly distributed throughout the nuclear volume (**Supplementary Fig. 3**). Above a threshold concentration, the system undergoes a phase transition in which the rings phase-separate into a condensate, marked by a sharp, switch-like drop in the radius of gyration, *R_g_*, a measure of the spatial extent of the chains in space (**Fig. 1g**; **Methods**). Consistently, the average pairwise distance between the centres of mass of the rings exhibits a drop at the same concentration (**Supplementary Fig. 4**). Within condensates, ecDNAs interact non-randomly, with contact preferences set by the genomic arrangement of their BRD4 binding sites (see below). This behaviour aligns with experimental observations of ecDNA hubs in SNU16 cells and other cancer systems^7,15,16^. The transition occurs at approximately 100 nM, consistent with the concentration range reported for *in vitro* phase separation of transcriptional condensates^40^ and with previous polymer models of ecDNA condensates^17^.

Summarizing, our minimal polymer model faithfully reproduces the molecular composition of SNU16 ecDNAs and captures their BRD4-driven phase separation into hubs at biologically relevant concentrations, prompting us to examine how condensation reshapes the system internal 3D architecture, mediates inter-molecular contacts across rings, and hence coordinates gene-enhancer interactions.

### HiChIP data validate the 3D structure of ecDNA condensates predicted by the model

To test the model predicted spatial conformations, and therefore the molecular mechanism it envisages, we compared contact maps generated *de novo* by MD simulations with independent H3K27ac HiChIP data from SNU16 cells^7^ (**Fig. 2a**). To enable direct comparison with HiChIP, whose reads are mapped onto the reference genome, we projected the simulated ecDNA coordinates and contacts onto the corresponding reference-genome locations (**Methods**). Note that this remapping pools contacts involving different ecDNA species and various copies of the same genomic locus, as well as interactions within individual molecules (*in-cis*) and between molecules (*in-trans*), into a single reference-coordinate matrix. The model, by contrast, resolves each of these contributions separately, as we detail below.

**Figure 2.**
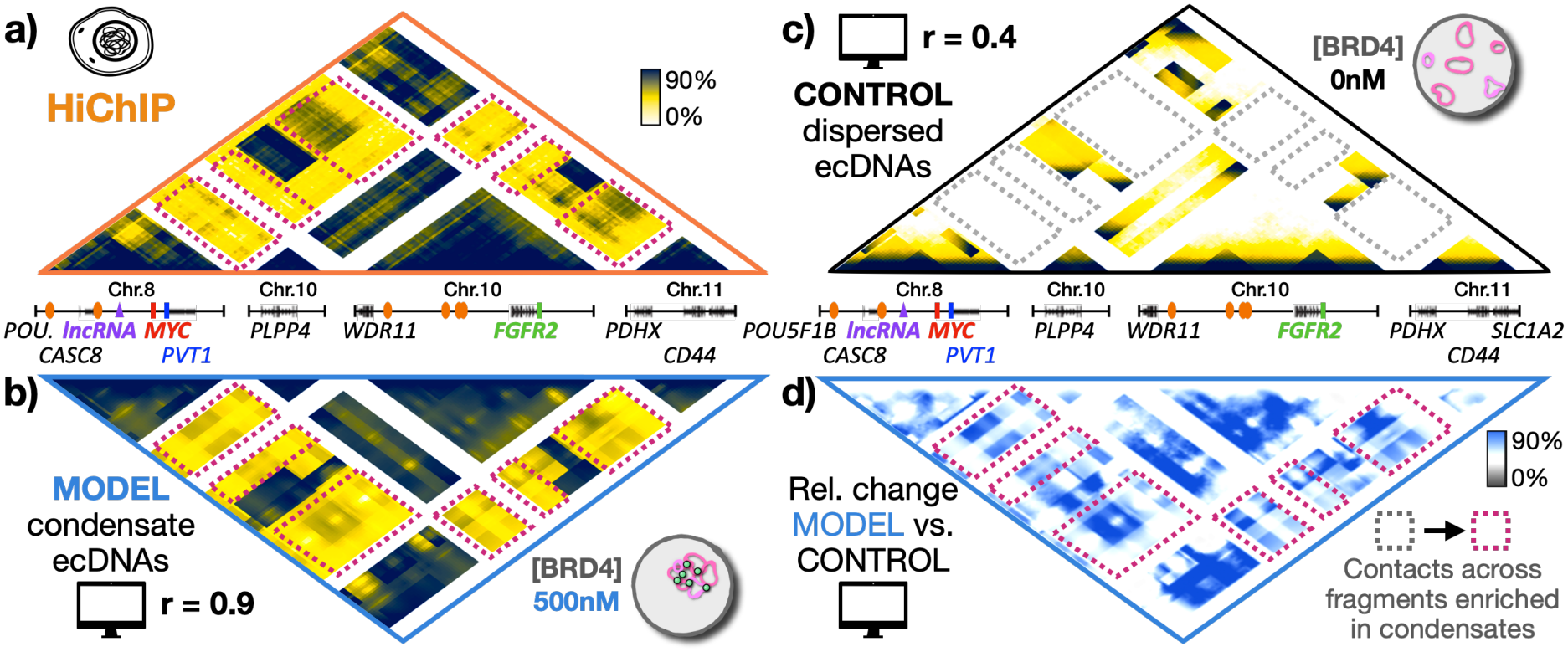
Model-predicted 3D contacts of ecDNA condensates are validated against independent H3K27ac HiChIP data. **a)** To validate the model predicted conformation of ecDNA condensates, we consider SNU16 H3K27ac HiChIP contact data (20 kb resolution)^7^. Genes and regulatory elements (orange) of ecDNA fragments are annotated along the reference-genome coordinates. **b)** The reference-genome remapped contact matrix predicted by the model in a condensate system has a strong correlation with HiChIP data (Pearson r = 0.9) and reproduces the observed pattern of contacts, providing a stringent validation of the model. **c)** In the dispersed control model, where rings are randomly folded and spatially separated, the contact matrix lacks several prominent cross-fragment interaction blocks but retains a residual correlation with HiChIP data (Pearson r = 0.4), indicating that part of the experimental contact pattern reflects only ecDNA sequence composition, proximity along individual rings and the pooling of contacts from overlapping genomic regions after reference-genome remapping. **d)** Relative contact changes between the condensed and dispersed model states highlight interactions specifically gained upon BRD4-driven condensation (**Methods**). Magenta dashed boxes in **a),b),d)** mark representative cross-fragment contact blocks enriched in condensates (corresponding to grey boxes in the dispersed state in **c)**). Overall, these results support the view that the 3D architecture of ecDNA condensates arises as an emergent feature of BRD4 molecular binding and polymer topology.

The reference-remapped contact matrix obtained from MD simulations of ecDNAs in the condensate state correlates strongly with HiChIP data (Pearson r = 0.9) in SNU16 nuclei with ecDNA hubs and well reproduces experimental contact patterns (**Fig. 2b**). The four segments of chromosomes 8, 10, and 11, from which ecDNA sequences originate, exhibit more expanded cross-region interactions than those observed in the CRISPR-CATCH correlation matrix (**Fig. 1f**), revealing that BRD4-mediated physical contacts extend well beyond those resulting solely from the genomic proximity of DNA windows along the heavily rearranged sequences of ecDNAs. As a control model, we considered the conformations of the polymers in the dispersed phase, with [BRD4]=0, where the rings fold randomly and remain spatially separated from each other. The resulting reference-remapped contact matrix (**Fig. 2c**) has a substantially lower correlation with HiChIP data (r = 0.4) and misses entire blocks of interactions evident in HiChIP. Its patterns more closely resemble those in the CRISPR-CATCH correlation matrix (**Fig. 1f**), thus reflecting contacts arising mainly from genomic proximity of DNA windows along the ecDNAs. The comparatively high residual correlation (0.4) indicates, though, that a non-trivial fraction of the entries in HiChIP maps derive from mere ecDNA sequence compositions and reference-genome remapping alone. Yet, those are insufficient to reproduce the experimental 3D contact architecture in SNU16, which is best captured by the structure of the ecDNA condensate.

The relative changes between the contact maps of the condensate and control models highlight the interactions acquired specifically through BRD4-driven condensation (**Fig. 2d; Methods**). Contact gains are substantial, exceeding 100% for numerous site pairs, and are not uniformly distributed across genomic regions. They concentrate in distinct interaction blocks that include loci bearing oncogenes and regulators, such as those around *MYC* and *FGFR2*, which are known to be co-amplified on ecDNAs in SNU16 cells^7,16,21^.

Overall, these results provide a stringent test of the model and validate the minimal hypothesis that BRD4-mediated interactions are sufficient to reproduce a relevant part of the contact patterns observed experimentally in SNU16 ecDNAs, revealing that much of the interactions arise as an emergent feature of polymer topology and molecular binding. The model also shows that loci bearing key SNU16 oncogenes (e.g., *MYC*, *FGFR2*) become enriched in contacts specifically through ecDNA condensation, well beyond those expected from sequence composition and proximity alone.

### Condensates establish a complex regulatory contact network in which different ecDNA species cooperate with specific roles

To investigate how individual ecDNAs contribute to regulatory contacts within condensates, we computed the system expanded contact matrix, in which each ecDNA type is represented as a distinct polymer along the native ecDNA coordinates, rather than collapsed onto the reference-genome as in HiChIP (**Fig. 3a**; **Methods**). This representation retains the identity of all six ecDNA species and resolves contacts both within individual polymers (*in-cis*) and across different ecDNA molecules (*in-trans*) in the condensate, including copies of the same ecDNA species.

**Figure 3.**
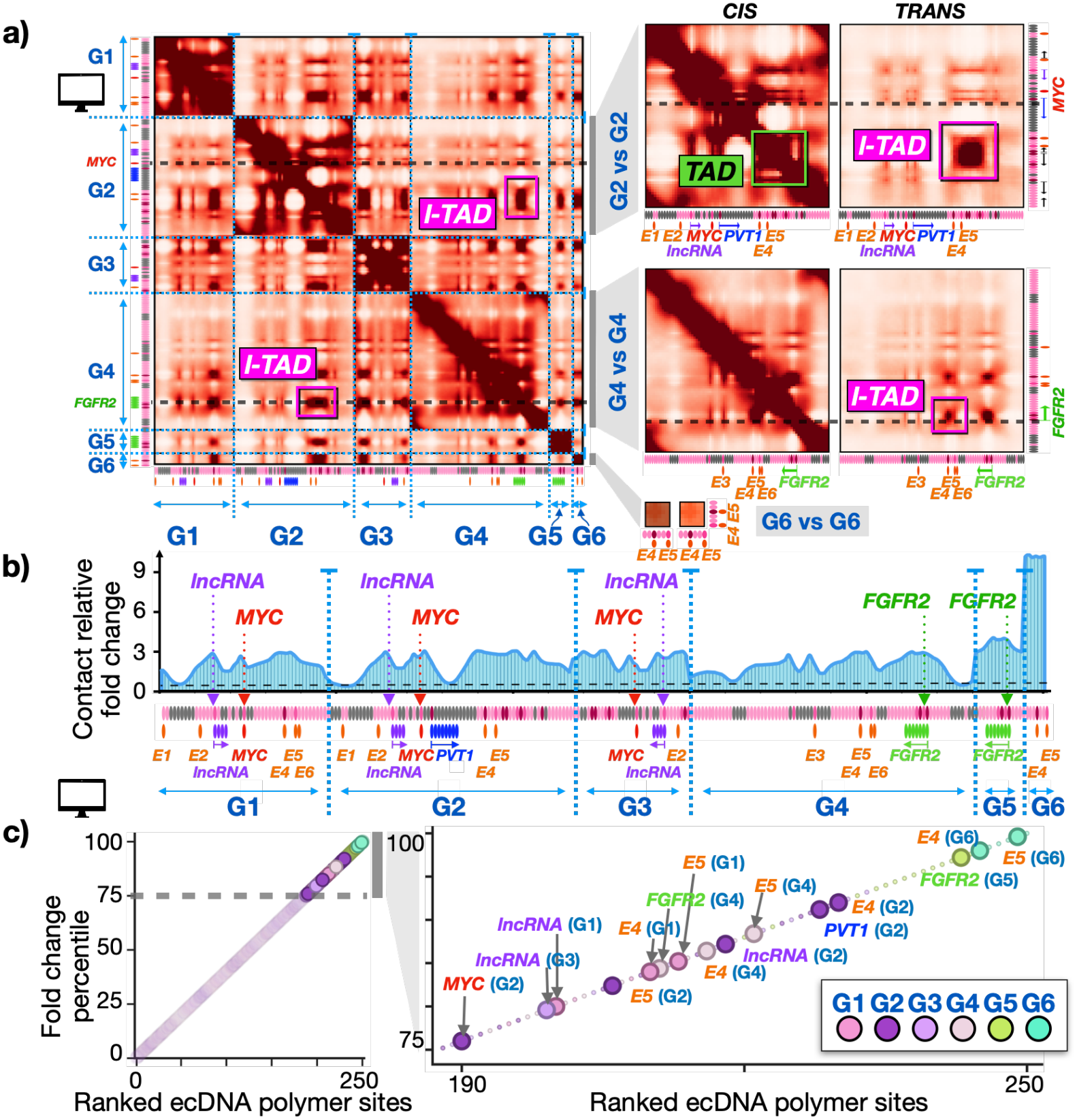
Condensates establish a complex regulatory network in which distinct ecDNA species have specific roles. **a)** The contact matrix predicted by the model in the condensed state is shown here in the expanded ecDNA coordinates. In this representation, repeated or overlapping genomic sequences on different ecDNAs are disentangled as distinct polymer regions, rather than collapsed onto the reference-genome as in HiChIP (**Methods**). The axes of the matrix are ordered by ecDNA group, from G1 to G6, and by bead position within each polymer. The matrix reveals the interactions within or between defined ecDNA species. It shows a complex network of contacts, including ecDNA species-specific *in-trans* associated contact domains (I-TADs) enriched in oncogenes and enhancers. The panels on the right show examples of same-group contacts for G2, G4 and G6, separated into *cis-*contacts, formed within the same ecDNA molecule, and *trans-*contacts, formed between different molecules of the same ecDNA type. **b)** Enrichment of total contacts at each polymer bead in the condensed state relative to the dispersed control (**Methods**). Peaks identify genomic regions whose contacts are preferentially enhanced upon BRD4-mediated condensation. They include known SNU16 genes, like *MYC* and *FGFR2*, and enhancer elements, *E1-E6*^7^, as well as additional sequences such as the *lncRNA-MC* (violet). The strongest enrichment occurs at G6, the enhancer-only ecDNA corresponding to CRISPR-CATCH bands 15/30^7^. **c)** Polymer sites ranked by contact enrichment (**Methods**), shown as percentile ranks (left), with an enlarged view of the top quartile (right). Colours identify ecDNA species, and labels indicate the genetic elements carried in the bead. Overall, the model contact map provides the blueprint of the complex, self-organised regulatory interaction network of SNU16 oncogenes, and reveals the specialised roles of distinct ecDNA molecules within a condensate.

The expanded contact matrix of the condensate reveals a complex, highly structured interaction network among the ecDNAs, where contacts are enriched into discrete domains and focal regions, rather than uniformly across the polymers (**Fig. 3a, Supplementary Fig. 5**). These patterns reflect the relative 3D arrangement of ecDNAs and are determined by polymer topology and by the genomic location and affinity of BRD4-binding sites in the model. They include intra-molecular contacts such as loops and topological domains (*in-cis*, TADs), as well as specific inter-molecular interactions, such as *in-trans* associated contact domains (I-TADs)^17^ and focal interactions between different ecDNA species. Caused by condensation, I-TADs preferentially form around high-affinity BRD4-binding regions and exhibit a significant enrichment in annotated oncogenes and regulatory elements, such as *E1-E6*^7^, compared with regions outside these domains (**Fig. 3a,b**; **Methods**). This suggests that I-TADs organise regulatory interactions *in-trans*, much as chromosomal TADs do *in-cis*^41–43^.

To test that this organisation specifically depends on the native arrangement of BRD4-binding sites, we run an *in-silico* experiment where we examined control polymer models in which the same sites are randomly located or equally spaced along ecDNAs. In these controls, contact patterns are substantially rearranged and I-TADs are no longer enriched for oncogenes and regulatory elements (**Methods**). As a further check, as mentioned, we considered a series of model variants with changes in binder interaction strengths or in the number of rings, which all preserved the contact architecture (Pearson r>0.95 relative to the main model; **Supplementary Fig. 2**). Thus, the selective organization and regulatory enrichment of I-TADs depend on the sequence-specific arrangement of binding sites, yet the predicted network remains highly robust to model parameter changes.

Contact profiles vary across genomic loci, and even between copies of the same locus on different rings, with the same enhancer sequences engaging different genes on different ecDNA species. For example, across the ecDNA population, the *E2-E6* regulatory elements form *in-trans* contacts and I-TADs involving *MYC* on G1-G3 and *FGFR2* on G4 and G5. Each species therefore contributes a distinct combination of genes and enhancers to I-TADs, where they interact with selected partners on other molecules, hence establishing a complex, specialised regulatory contact network. I-TAD strength also varies across ecDNA species and loci. For instance, the enhancer-only ecDNA G6, carrying *E4* and *E5*, participates in I-TADs with the copy of *FGFR2* on both G4 and G5; however, the former I-TAD has significantly stronger interactions than the latter. Other genes, such as *POU5F1B* on G1 and G2, remain outside I-TADs and lack enhanced regulatory interactions, highlighting the selectivity of contact enhancement within condensates.

In contrast, the architecture of the system in the dispersed phase is radically different. Its expanded contact matrix lacks the structured intermolecular patterns observed in condensates (**Supplementary Fig. 3; Methods**): *cis* contacts are concentrated along the diagonal, reflecting mere genomic proximity along individual rings, whereas *trans* contacts are weak and diffuse, as expected for randomly folded and displaced rings.

To identify loci that preferentially gain contacts upon condensation, for each individual polymer bead in the expanded ecDNA representation, we calculated the relative fold change of its total contacts in the condensed versus the dispersed state (**Fig. 3b**; **Methods**). On average, across ecDNA sequences, this fold change is above twofold, 2.3, but individual loci exhibit markedly different contact variations, with some remaining nearly unchanged and others experiencing strong increases. Fold change peaks mark loci whose interaction networks are preferentially strengthened upon condensation. Notably, prominent peaks in the top quartile of the distribution coincide with oncogenes and regulatory elements previously identified in SNU16, such as *MYC*, *PVT1*, and *FGFR2*, and the enhancers *E1-E6*^7,16^ (**Fig. 3c**), which all belong to I-TADs.

The top quartile of contact-enriched ecDNA sites also includes a previously uncharacterised *lncRNA* locus, termed here *lncRNA-MC* (Ensembl ENSG00000286266; also annotated as AC104370.1), whose contact enrichment is comparable to that of *MYC* and *FGFR2*, marking ecDNA condensates in SNU16. In the reference-genome annotation, this locus spans 74 kb in the intergenic region between *CASC8* and *MYC* on chromosome 8. It is present on G1, G2 and G3 (violet in **Fig. 3b**), and its biological function remains unknown. To test the predicted contact enrichment of *lncRNA-MC*, we compared its model-derived virtual 4C profile, remapped onto reference-genome coordinates, with the corresponding H3K27ac HiChIP profile and found a Pearson correlation of *r* = 0.8 (**Fig. 4a**; details below).

**Figure 4.**
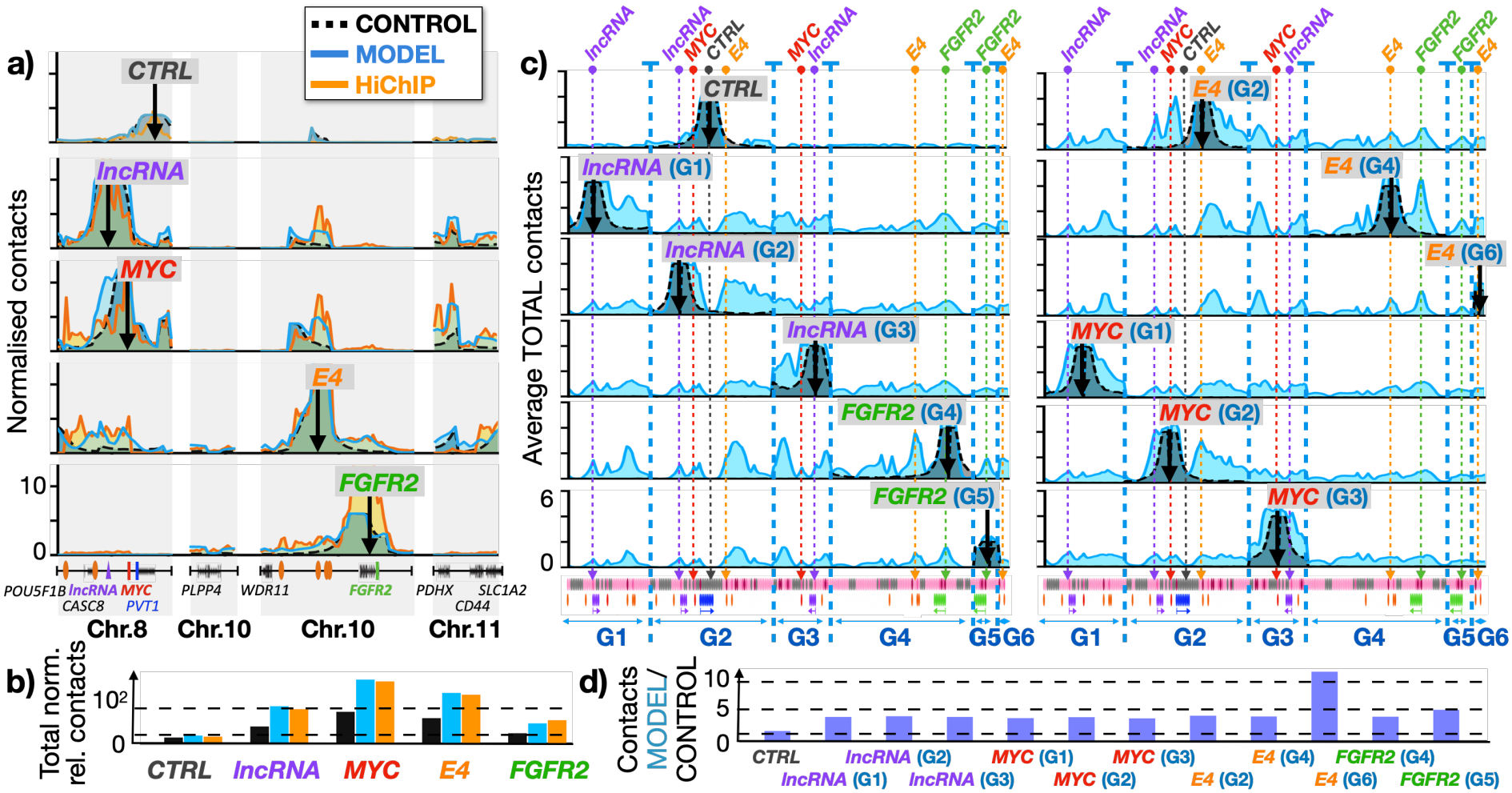
Genomic loci exhibit copy-specific, context dependent interaction profiles within ecDNA condensates. **a)** Reference-genome-remapped virtual 4C profiles from the condensate model (blue), H3K27ac HiChIP data^7^ (orange) and the dispersed control model (black dashed lines) (**Methods**). Viewpoints (black vertical arrows) are selected from contact-enriched loci identified in Fig. 3b. They include *MYC*, *FGFR2*, enhancer *E4* and *lncRNA-MC*, together with a control site (*CTRL*) that is a weakly interacting bead downstream of *PVT1* on G2. Across viewpoints, virtual 4C profiles from the condensate model correlate more strongly with HiChIP than those from the dispersed control (mean Pearson *r* = 0.8 versus 0.5). **b)** The model consistently reproduces the total normalised contact levels observed experimentally across viewpoints in **a)** (**Methods**). **c)** Model-predicted virtual 4C profiles in the expanded, native ecDNA coordinates deconvolve contacts arising from distinct copies of genomic regions residing on different ecDNA types, as well as their interactions *in-cis-* and *in-trans* (which are confounded in reference-genome-remapped HiChIP data). Blue long-dashed lines separate G1-G6, and coloured markers indicate annotated genes and regulatory elements. These profiles reveal that equivalent loci along the linear genome are not necessarily equivalent in 3D, as their contact patterns vary according to the ecDNA context in which they are located. **d)** Ratio of total contacts in the condensate model to those in the dispersed control for each viewpoint in **c)**. *CTRL* remains close to the baseline value of 1, whereas the *MYC*, *FGFR2*, *E4* and *lncRNA-MC* viewpoints across ecDNA species show approximately three- to fivefold increases in total contacts, with a greater than tenfold gain for *E4* on G6.

The largest contact enrichment among ecDNA species is a tenfold increase at G6, the small enhancer-only ecDNA previously identified in CRISPR-CATCH “bands 15/30”^7^ (**Fig. 3b,c**). Its *E4* and *E5* enhancers are therefore among the sites most strongly engaged in the condensate contact network, strengthening the notion that G6 is a key player in I-TAD regulatory activities. These results also support the ecDNA specialisation model, in which ecDNA species carrying distinct coding and regulatory elements contribute complementary functions within the shared environment of the condensate^7,21^. The polymer model highlights a physical basis for G6 role: its small size and BRD4-rich composition make it highly mobile and accessible to other ecDNAs. Therefore, enhancer-only ecDNAs contribute to stabilise the condensate structure and to facilitate specialised gene-enhancer intermolecular regulatory contacts. Similarly, the copy of *FGFR2* on G5, the second smallest ecDNA species, shows a larger relative gain in total contacts than its counterpart on G4 (**Fig. 3b,c**).

Taken together, these findings show how ecDNA condensates can act as complex regulatory units and clarify the underlying physical mechanisms. Self-assembled by BRD4-mediated polymer phase separation, condensates organise ecDNA molecules into a network of specific domains and focal contacts, shaped by the linear arrangement and affinity of BRD4-binding sites and polymer topology. The twofold increase of contacts from the dispersed to the condensed state (**Fig. 3b**) shows that phase separation boosts interactions by more than copy number alone would predict. Contact enhancement is selective, though, and the largest gains regard known SNU16 oncogenes and enhancers, like *MYC*, *FGFR2* and *E1-E6*^7^, as well as previously overlooked loci, such as *lncRNA-MC*. In the high-density environment of I-TADs, those elements can contact many partners on different rings, so the number of accessible and productive interactions grows combinatorially. Other genes, including *POU5F1B* on G1 and G2, remain outside I-TADs and lack comparable contact gains, indicating how gene-specific differences in regulatory inputs are orchestrated. While different ecDNAs bring distinct combinations of genes and enhancers into contact domains, ecDNA species can also have different roles: for example, small, highly mobile enhancer-rings promote gene-enhancer cooperation across molecules and help to stabilise the architecture. Condensation thus turns a set of heterogeneous circular DNAs into a specialised, cooperative regulatory machine.

### EcDNA oncogenes have context-dependent interaction profiles within condensates

To tell apart the interaction profiles of different copies of the same genomic regions along ecDNAs, a piece of information inaccessible by HiChIP, we next computed virtual 4C tracks along the expanded polymer-coordinates. Viewpoints were selected among the sites with high contact-enrichment peaks (**Fig. 3b**,**c**), focusing on oncogenes such as *MYC* and *FGFR2*, regulatory elements, such as *E4*, and the novel *lncRNA-MC*, whereas a site devoid of interactions, downstream of *PVT1* on G2, was used as a control (*CTRL* in **Fig. 4**; **Methods**).

First, we checked how the model-predicted virtual 4C profiles, collapsed onto the reference-genome, compare with their corresponding tracks extracted from independent HiChIP data (**Fig. 4a**). While the model in the dispersed phase has only a baseline landscape of random interactions (control model, dashed black line in **Fig.4a**) that only partially captures experimental signals (*r* = 0.5 on average), the predicted profile upon condensation recapitulates the structure of peaks observed in the experiments with a much higher degree of accuracy across all the selected viewpoints (*r* = 0.8 on average, **Methods**). The total relative contact enrichment predicted by the model also matches that measured by HiChIP with respect to the control case (**Fig. 4b**). This agreement provides a further, detailed validation of the minimal molecular ingredients and mechanisms envisaged by the model, supporting the proposed scenario on the origin of condensate self-assembly and their complex pattern of regulatory interactions.

However, collapsing the data onto the reference-genome obscures information on individual ecDNAs. To resolve single-molecule interactions, their organisation and diversity, we next analysed the model 4C contact profiles along the expanded, i.e., native, genetic coordinates of SNU16 ecDNAs (**Fig. 4c**, **Methods**). In a condensate, the contacts of the control site on G2, *CTRL*, are only marginally higher than the baseline of the dispersed phase and related to mere genomic proximity *in-cis* (**Fig.4c,d**). By contrast, the copies of *MYC*, *FGFR2*, *E4* and *lncRNA-MC* across ecDNA types exhibit approximately three- to fivefold increases over the baseline, with an above tenfold gain for *E4* on G6 (**Fig.4d**). Moreover, their 4C main contact peaks along the ecDNA sequences coincide with copies of *MYC*, *FGFR2*, *lncRNA-MC* and *E2-E6* (**Fig. 4c**).

Although absolute contact counts scale with the copy number of each ecDNA species in the condensate, copies of the same genomic locus show species-specific interaction patterns on top of a common set of enriched contacts, especially *in cis*. For example, the copies of *MYC* on G1 and G2 contact overlapping sets of ecDNA regions with different relative strengths, giving distinct virtual 4C profiles that share a common contact landscape (**Fig. 4c**). Thus, equivalent linear genomic loci are not necessarily equivalent in 3D, as their contact patterns can vary according to the ecDNA species carrying them.

Together, these results provide a comprehensive, species-resolved picture of the contact landscape in a condensate, consistent with virtual 4C profiles derived from reference-genome-mapped HiChIP data. They reveal how important oncogenes and enhancers, such as *MYC*, *FGFR2*, *E1-6*, or *lncRNA-MC*, engage in selective, context-dependent intermolecular contacts that link distinct ecDNA species into a shared, complex regulatory network.

### Condensate 3D structure is radially stratified by ecDNA types according to their genomic sizes

Moving beyond the analysis of the average network of contacts, we next investigated the 3D structure of condensates, resolved at the single-molecule level in our polymer model. Individual condensates have roughly ellipsoidal conformations (**Fig. 5a, Supplementary Fig. 6**), with their constituent ecDNA species broadly and dynamically distributed throughout their volume (**Fig. 5b**), as shown by their wide radial density distributions (**Fig. 5c; Methods**). Within this stochastic environment, however, distinct ecDNA species occupy preferential radial positions. Specifically, smaller ecDNA molecules localize particularly to the condensate core, whereas larger rings occupy the outer shells (**Fig. 5c, Supplementary Fig. 7**). For instance, 40% of the mass of the short (120 kb), enhancer-only ecDNA G6 resides within half of the condensate radius of gyration, *R_g_*, compared with less than 10% for all other species (**Fig. 5c**, inset). Furthermore, the average distance, *R*, of different ecDNA species, from the condensate centre of mass scales with their genomic size, *G*, as a power law, *R/R_g_ ∝ G^ν^*, with an exponent *ν* =0.22 across the size range of SNU16 ecDNAs (**Fig. 5d**). This is in line with scaling behaviours known from polymer physics^38,39^.

**Figure 5.**
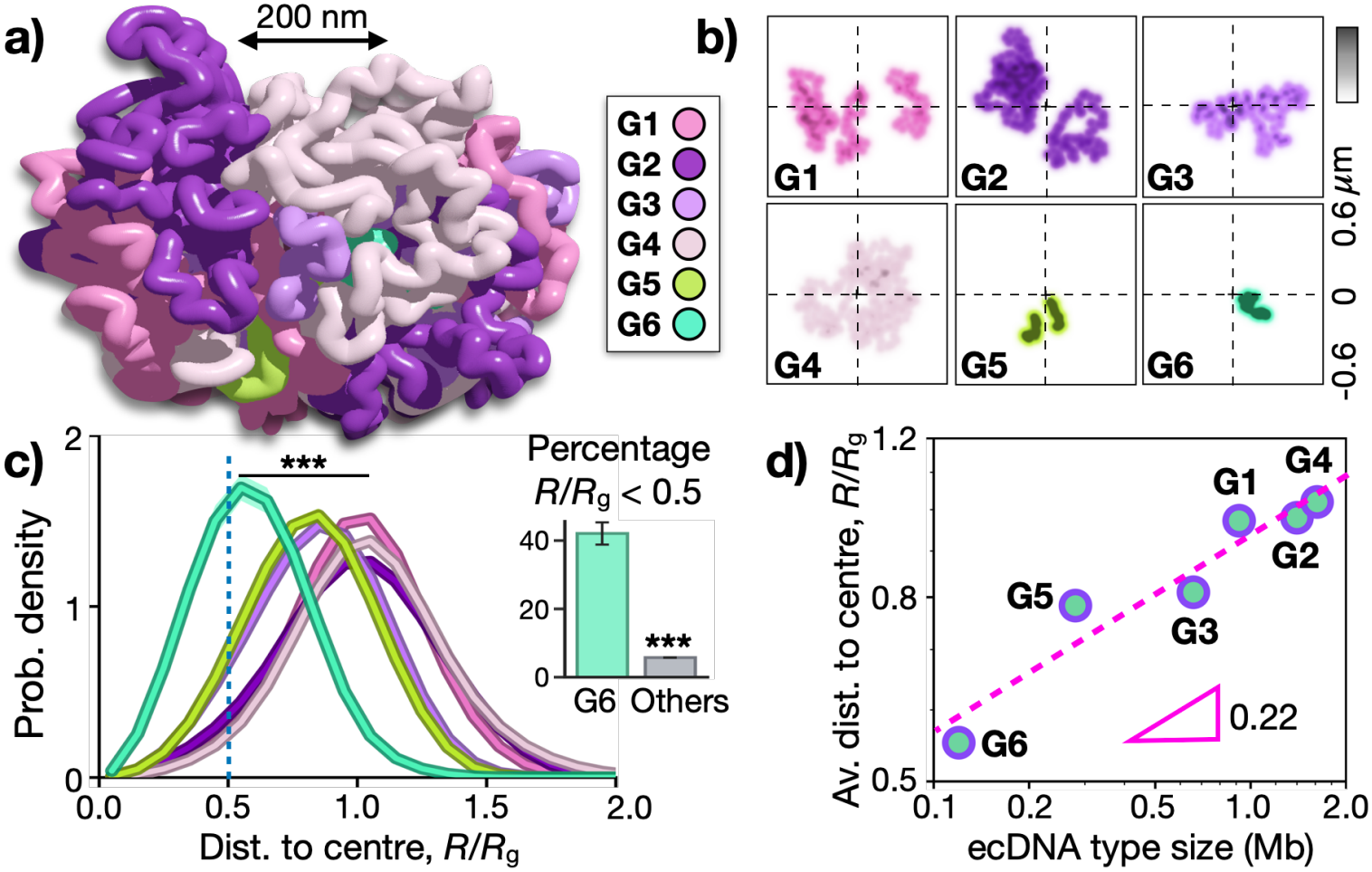
EcDNA species are radially stratified within the condensate 3D structure according to their genomic size. **a)** Representative 3D conformation of an individual ecDNA condensate model in SNU16. Colours identify the six ecDNA species, G1-G6. Scale bar, 200 nm. **b)** Planar projections of the spatial distribution of distinct ecDNA species within the condensate in **a)** (**Methods**). **c)** Radial mass density of each ecDNA species as a function of distance, *R*, from the condensate centre of mass, normalised by the condensate radius of gyration, *R_g_*. The broad profiles reflect the dynamic arrangement of the molecules in space. Yet, smaller rings, such as the enhancer-only G6 and *FGFR2*-bearing G5, preferentially occupy the condensate core, whereas larger species, e.g., *MYC*- and *lncRNA-MC*-bearing G1 and G2, extend to the outer shells. Inset, percentage of mass within *R*/*R_g_* <0.5, comparing G6 with the other ecDNA species. Holm-adjusted *P* < 0.001 (paired permutation test, main panel; two-sided paired *t*-test, inset). **d)** Mean radial distance, *R*, of each ecDNA species from the condensate centre of mass, normalised by *R_g_*, as a function of genomic size, *G* (**Methods**). The dashed line shows a power-law fit, *R/R_g_ ∝ G*^0.22^. This radial stratification of ecDNA type stoichiometry adds further layers of complexity to the functional organisation of condensates as oncogene regulatory units.

Overall, that reveals a global organisation of condensate architecture in which the local stoichiometry of differently sized rings is tuned systematically along the radial distance by basic physical properties. The condensate core is relatively enriched in small enhancer-only (G6) and *FGFR2*-bearing (G5) ecDNAs, whereas larger species, including *MYC*- and *lncRNA-MC*-bearing rings (G1-G2), preferentially occupy the periphery, potentially favouring distinct intermolecular regulatory environments in distinct radial regions. This spatial arrangement hints at a formidable, further level of functional complexity and specialisation achievable within ecDNA condensates as oncogenic regulatory units.

## DISCUSSION

We developed a polymer-physics model to investigate how heterogeneous SNU16 ecDNAs fold and self-assemble into condensates at the single-molecule level. By combining genetic sequence data from CRISPR-CATCH with BRD4 ChIP-seq profiles^7^, we constructed a model of polymer rings that accurately represents the population of SNU16 ecDNA species and their complex chromosomal fragment arrangements. In this minimal model, diffusing multivalent BRD4-containing complexes bridge binding sites along the polymers, mediating contacts within and between rings. The model tracks the locations of genes and regulatory elements, as experimentally mapped^7^, to resolve the network of their spatial interactions. The concentration of BRD4 regulates the transition of the system between its two thermodynamic phases and their respective folding classes: rings that are spatially dispersed and that phase-separate in a condensate.

The reference-remapped contact matrix predicted by the model in the condensed state recapitulates independent SNU16 H3K27ac HiChIP data with high accuracy (r=0.9), substantially improving on the dispersed control model (r=0.4), in which contacts are random and mainly reflect proximity along rearranged ecDNA sequences. This indicates that polymer topology and specialised physical 3D interactions induced by BRD4 mediated phase-separation can explain a substantial part of the 3D structure of ecDNA condensates. The control residual correlation with HiChIP highlights, though, the contribution of sequence composition and molecular abundance to HiChIP patterns.

The model nevertheless is a simplified description of ecDNAs. It is a coarse-grained representation of the DNA fibre at a 20 kb resolution that neglects factors such as nuclear crowding and viscoelastic responses in the nuclear environment. Yet, the system macroscopic features do not depend on the model microscopic details, as its thermodynamic states fall into universality classes as discovered in polymer physics^38,39^. This supports the general validity of the results of this simplified, yet computationally tractable model. Additionally, the model only accounts for BRD4-mediated interactions, overlooking other molecular factors that might collaborate to shape the regulatory architecture of ecDNA condensates. On the other hand, it can be used to identify putative additional factors needed to further improve the comparison with HiChIP data, that contribute to the organisation and function of ecDNA condensates.

Furthermore, the model only elucidates the 3D structure of ecDNAs and its impact on regulatory interactions, whereas the combined action of their genes and enhancers needs to be experimentally assessed to reveal biological, e.g. transcriptional, functions, although this goes beyond the scope of this work. Interestingly, evidence in COLO320DM ecDNAs indicates a surprisingly linear relationship between frequencies of oncogene regulatory contacts and transcriptional levels^17^, but in general this scenario is likely to be more complicated depending on the genomic and cellular context.

A central outcome of the model is that it explains the general molecular and physical mechanisms that underpin the recently proposed concept of ecDNA transcriptional hub, where distinct ecDNA species cooperate carrying coding and regulatory sequences^1,7,14–16^. The model can resolve the 3D structure of each single molecule in the condensate, which is concealed in HiChIP reference-genome mapped data, thereby clarifying the specific structural and regulatory roles of different ecDNA types.

Self-assembled by polymer phase separation, condensates emerge as conformationally dynamic structures that maintain, though, a conserved scaffold of key interactions at specific genomic loci, ultimately determined by position and affinity of their binding sites. Alongside intramolecular (*in-cis*) regulatory contact domains within single rings, condensates establish a wide array of *in-trans* associated contact domains (I-TADs) between different rings^17^. In SNU16, I-TADs are notably enriched with important oncogenes like *MYC* and *FGFR2*, regulators such as *E1-E6*^7^, and previously overlooked sequences like *lncRNA-MC*. I-TADs create local environments where genes and enhancers have contact frequencies enhanced beyond copy number effects because of their high-density and combinatorial, promiscuous interactions. Genes excluded from I-TADs, such as *POU5F1B*, lack such a regulatory contact boost, illustrating the selectivity of this mechanism.

Different ecDNA species contribute distinct combinations of genes and regulatory elements to different I-TADs, collectively establishing a specialised regulatory network. For example, *E4* on enhancer-only ecDNAs preferentially contacts *FGFR2*, whereas *E4* on *MYC*-bearing molecules preferentially engages with *MYC*. When remapped onto reference-genome coordinates, the model-predicted virtual 4C profiles agree with those from independent HiChIP data. Yet, their expanded representation resolves interactions at the single-molecule level that are inaccessible from HiChIP, distinguishing contributions that are pooled in the experiments. That reveals that equivalent loci along the one-dimensional DNA sequence are not necessarily equivalent in three dimensions, as oncogenes and regulators exhibit context-dependent contacts across different ecDNA types.

Beyond facilitating specialised oncogene-enhancer communications, ecDNAs exhibit an additional layer of spatial organisation within the regulatory 3D structure of the condensate: distinct species occupy preferential radial positions associated with their genomic size. Smaller, mobile species, including SNU16 enhancer-only and *FGFR2*-bearing rings, interact preferentially within the condensate core, while larger *MYC*- and *lncRNA-MC*-bearing rings form regulatory contacts predominantly in the outer shells, which may accommodate distinct regulatory environments at different radial depths. That provides a physical rationale for the different roles of ecDNA types and for their evolutionary maintenance in tumour progression. Finally, the high number of ecDNAs within condensates has been proposed to reduce the noise-to-signal ratio of regulatory contacts, hence stabilising oncogene control^44^.

This emergent spatial organization hints at the remarkable functional complexity and specialization achievable by ecDNA condensates where heterogeneous, complementary ecDNA species cooperate to establish a new type of powerful oncogenic regulatory machine. More broadly, our polymer models can help tell apart distinct scenarios on the roles of the involved molecular factors, potentially guiding the identification of actionable targets for novel therapeutic approaches.

## ACKNOWLEDGMENTS

MN and MC acknowledge computer resources from INFN, CINECA, ENEA CRESCO/ ENEAGRID^45^ and Ibisco at the University of Naples.

## AUTHOR CONTRIBUTIONS

MN and MC designed the project. MC, MN and SG developed the modelling with help from SK. MC and SG ran computer simulations and performed data analyses with help from SK. MC and MN wrote the manuscript with inputs from SG and SK.

